# Bulk2STATE extends single-cell perturbation modelling to bulk transcriptomes

**DOI:** 10.64898/2026.12.22.776085

**Authors:** Qiantong Liang, Xinning Guo, Qing Rex Lyu

## Abstract

Virtual cell models such as the STATE model provide a tool for predicting cellular responses to perturbations. However, the reliance on single-cell data limits their ability to use extensive bulk transcriptomic resources. Here we introduce Bulk2STATE, a generative framework that enables STATE to predict perturbation responses using bulk transcriptomes as both cellular inputs and perturbation supervision. In the cell line benchmark, replacing measured single-cell inputs with Bulk2STATE generations from independent bulk datasets preserves the predictive performance of STATE. Bulk2STATE also adapts STATE using measured bulk perturbation responses. In the immune cell benchmark, it achieves prediction accuracy comparable to the single-cell workflow. Bulk2STATE predicts responses in diverse biological contexts across public perturbation studies. These results support applications in systems lacking single-cell data. Our framework bridges conventional bulk transcriptomic resources and virtual cell models, expanding the scope of computational perturbation studies.

## Introduction

Artificial intelligence virtual cells (AIVCs) aim to model cellular states and predict responses to perturbations by learning from large-scale, multimodal biological datasets [1]. Combining single-cell RNA sequencing (scRNA-seq) with genetic and pharmacological perturbations has generated extensive datasets linking individual perturbations to transcriptional responses [2,3]. Recently, STATE was developed to predict perturbation responses across cellular contexts [4]. It integrates a state embedding (SE) model that represents individual-cell gene expression profiles and a state transition (ST) model that predicts cell responses to a specified perturbation [4]. The three main benchmark datasets covered genetic perturbations in four human cell lines, drug treatments in 50 cancer cell lines, and cytokine stimulation in 18 immune cell types. STATE outperformed the best competing baseline for perturbation discrimination on all three datasets within the training perturbation range [4]. STATE can also predict responses to seen perturbations in cellular contexts for which no perturbation data were available during training; however, these predictions require single-cell expression profiles under control conditions [4].

Publicly available bulk RNA-seq datasets span a wide range of cellular backgrounds. Sample annotations from both the training and test sets of PreBULK, the dataset used to develop BulkFormer [5], were analyzed alongside those from the Cancer Cell Line Encyclopedia (CCLE) [6]. A total of 3,405 distinct candidate human cell lines, including 2,322 cancer cell lines, 684 transformed cell lines, 108 induced pluripotent stem cell lines and 90 embryonic stem cell lines, were identified (**Supplementary Table 1**). This diversity could greatly extend the applicability of STATE to cellular backgrounds for which single-cell transcriptomic data remain relatively scarce. However, bulk RNA-seq measures population-averaged gene expression [7,8] and does not directly provide the individual cellular expression profiles required by STATE [4].

Existing approaches to inferring cellular-level information from bulk transcriptomes include deconvolution and generative modelling. Deconvolution methods have advanced from estimating cell type composition [9] to inferring cell type-specific gene expression [10,11]. Recently, ConDecon and Statescope improve cell-state inference using reference cell probabilities [12] and DNA-derived tumor purity estimates [13], respectively. Bulk2Space generates single-cell profiles from bulk transcriptomes using a reference-trained β-VAE [8], whereas scSemiProfiler infers cohort-wide single-cell profiles using bulk data and representative single-cell measurements [14]. bulk2scDiff generates cell populations through pseudobulk-conditioned diffusion [15], while DeSCENT integrates bulk and inferred single-cell profiles for cancer survival analysis [16]. These studies lay the foundation for inferring cellular-level information from bulk transcriptomes and conducting downstream biological analyses. However, whether these generations can substitute for measured single cells in perturbation prediction remains unclear. STATE uses self-attention across cells to model within-population heterogeneity when predicting perturbation responses [4]. Extending STATE to bulk transcriptomes requires generating cell populations that recapitulate the target bulk expression profile while preserving broad gene coverage and biologically plausible cell-to-cell variation. A key challenge is determining whether these populations retain sufficient sample-specific information to support accurate perturbation prediction.

Here, we introduce Bulk2STATE, a generative framework that enables STATE to predict perturbation responses from bulk transcriptomes. Bulk2STATE estimates cell-type proportions from bulk expression profiles and integrates a gene-level Transformer [17], a conditional Bayesian Flow Network (BFN) [18] and a dual-decoder architecture to generate heterogeneous cell populations with expression profiles spanning 20,068 genes for downstream STATE encoding. We show that these populations recapitulate major cellular compartments and retain lineage- and patient-associated transcriptional information. To assess whether generated cells could substitute for measured cells, we evaluated Bulk2STATE on a subset of the Tahoe-100M benchmark [3] using independent bulk transcriptomes from CCLE [6] and Genentech [19]. For both sources, bulk-derived inputs met the overall non-inferiority criteria for perturbation discrimination and differential expression correlation relative to measured single-cell inputs. Beyond inference, we adapted STATE-ST to predict population-level responses using bulk perturbation measurements as supervision. Predictions in held-out biological backgrounds met our joint statistical criteria in 38 of 79 public perturbation studies. These studies included cell populations absent from the original STATE benchmarks, such as primary hepatocytes and induced pluripotent stem cell-derived cardiomyocytes. These studies demonstrate the potential of existing bulk transcriptomic resources to expand the biological scope of perturbation modelling.

## Results

### Overview of Bulk2STATE

Bulk2STATE is a deep generative framework that enables STATE to model cellular states and predict perturbation responses from bulk RNA sequencing (RNA-seq) data (**Fig. 1**). Bulk2STATE addresses two key challenges: reconstructing cellular heterogeneity from aggregate expression measurements and achieving sufficient gene coverage for downstream STATE encoding. Here, Bulk2STATE integrates cell-type composition estimation, a gene-level Transformer, a conditional Bayesian flow network and a dual-decoder architecture to generate single-cell expression profiles.

**Fig. 1.**
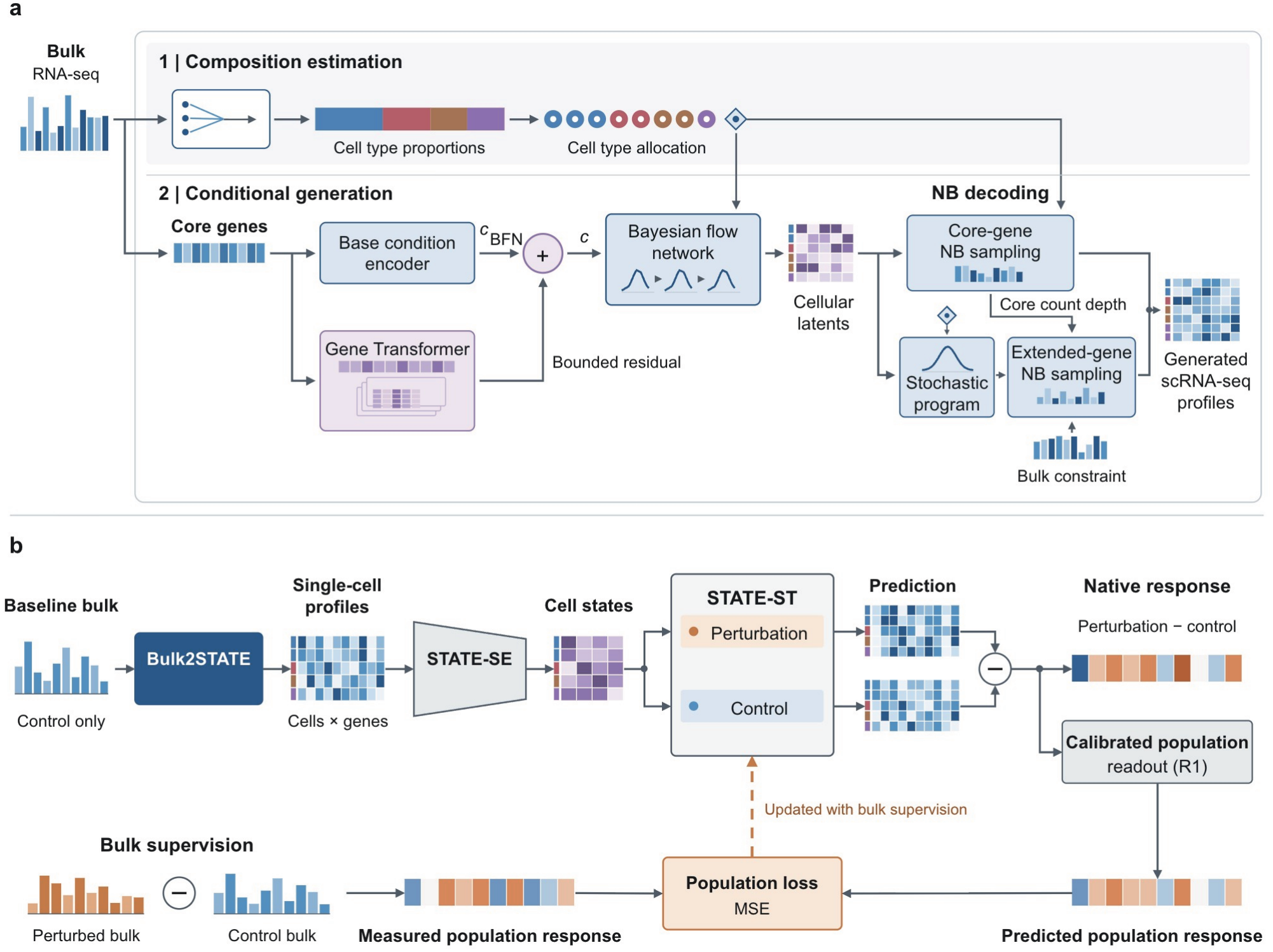
Bulk2STATE extends STATE to bulk transcriptomes. **a**, Architecture of Bulk2STATE, comprising cell-type composition estimation and bulk-conditioned cellular expression generation through a gene Transformer, a Bayesian flow network and negative binomial decoding. **b**, Integration of bulk-derived cell populations with STATE, enabling perturbation prediction, calibrated population-level readout and direct supervision of STATE-ST using measured bulk responses. Alt text: Arrows trace how Bulk2STATE estimates cell-type proportions and generates single-cell profiles from bulk expression. A feedback loop uses measured bulk responses to update the STATE prediction model.

Bulk2STATE generates single-cell expression profiles through operation in two steps: cell-type composition estimation and expression generation. The core gene space is derived from the 2,000 highly variable genes (HVGs) used in STATE for the Tahoe perturbation benchmark. In the composition estimation stage, training datasets provide paired bulk RNA-seq and scRNA-seq profiles with annotation. A bulk adaptation network aligns bulk expression with the corresponding aggregated single-cell expression, and a composition predictor learns to estimate cell-type abundances. During inference, the trained module predicts cellular composition from the target bulk profile and assigns cell-type labels through systematic resampling. In the generation stage, a base condition encoder projects the core-gene expression profile into a sample representation, while a gene Transformer captures intergene expression relationships through self-attention and attention pooling. The Transformer refines the base representation through a bounded residual connection, incorporating contextualized gene information. A conditional Bayesian flow network (BFN) combines the refined representation with the allocated cell-type embeddings to sample cellular latent states from the learned conditional distributions.

STATE-SE uses broader transcriptional information than the core gene panel to encode cellular states. To accommodate this distinction, we designed a dual-decoder architecture that decouples core cellular latent modelling from broad-gene expression generation. The core-gene decoder generates expression counts from cellular latent states using negative binomial (NB) sampling, incorporating cell-type information and source-derived technical depth. The extended-gene decoder integrates cellular latent information, stochastic expression programs and core-gene count depth, while using the measured target bulk profile to constrain population-level expression. These two decoders extend cellular generation beyond the HVG-derived core panel to a broad expression space comprising 20,068 gene positions, providing single-cell transcriptomes with extensive gene coverage for downstream STATE modelling. The generated single-cell expression profiles are encoded by STATE-SE and supplied to STATE-ST through the same cellular input interface used for measured cells (**Fig. 1b**). Bulk2STATE supports two complementary strategies: substituting measured single-cell inputs with bulk-derived cellular populations and adapting STATE-ST using experimentally measured bulk perturbation responses. A calibrated population readout connects predicted cellular responses to bulk measurements, enabling population-level supervision. These strategies extend the inference and supervision modalities of STATE, enabling perturbation modelling across diverse bulk-profiled biological systems.

### Bulk2STATE captures cellular structure and supports STATE encoding

We first pretrained Bulk2STATE on Tahoe-100M [3] and paired bulk and single-cell transcriptomes from a breast cancer cohort [20]. We evaluated cellular reconstruction in 24 breast cancer patients and assessed cross-tissue generalization in an independent cohort of seven ovarian cancer patients [21]. We compared Bulk2STATE with resampling, Bulk2Space and scSemiProfiler. Bulk2STATE generated populations that capture the major epithelial, stromal and immune compartments observed in measured cells (**Fig. 2a**). Across 8 complementary metrics, Bulk2STATE achieved favorable performance in cellular composition and population coverage (**Fig. 2b**). Composition mean absolute errors were 11.74 and 13.43 percentage points in breast and ovarian cancer, respectively, while lineage coverage reached 99.4% and 100%.

**Fig. 2.**
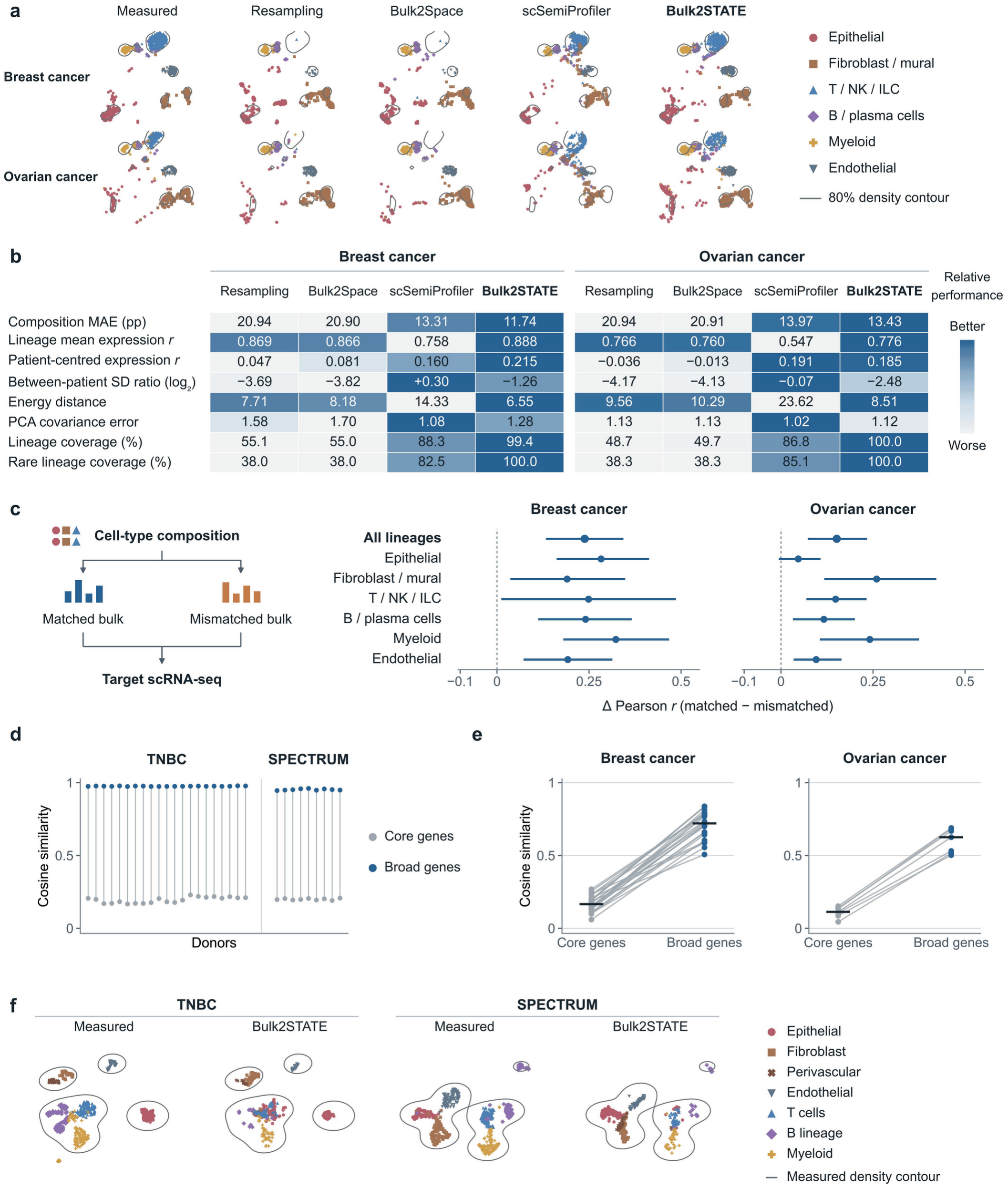
Cellular reconstruction and compatibility with STATE representations. **a**, Expression space projections of measured and reconstructed cellular populations from breast (n = 8 patients) and ovarian (n = 7 patients) cancer cohorts. Contours indicate the 80% density regions of measured cells. **b**, Comparison of four reconstruction methods across 8 metrics in breast (n = 24 patients) and ovarian (n = 7 patients) cancer cohorts. Color indicates relative performance within each metric and cohort. **c**, Paired differences in lineage-centered expression correlations between matched and mismatched bulk conditioning at fixed cell-type allocation. Points and bars indicate means and 95% confidence intervals (CIs). **d**, Cosine similarity between STATE embeddings obtained from core- or broad-gene inputs and those obtained from full measured inputs (n = 21 TNBC and 9 SPECTRUM donors). **e**, Cosine similarity between generated and measured lineage representations using core- and broad-gene inputs. Lines connect values for each patient. Black horizontal bars indicate medians. **f**, STATE embedding space projections of cells generated from TCGA-BRCA and TCGA-OV bulk transcriptomes and measured cells from independent TNBC and SPECTRUM. MAE, mean absolute error; pp, percentage points; SD, standard deviation; PCA, principal component analysis; TNBC, triple-negative breast cancer. Alt text: In breast and ovarian tumours, paired lines rise from the core to the broad gene panel, showing closer agreement between generated and measured cell states.

To investigate whether bulk conditioning can capture expression information beyond cellular composition, we exchanged bulk expression profiles between patients while keeping cell-type allocation. Replacing mismatched expression conditions with correct profiles increased lineage-centered expression correlations (**Fig. 2c**). These results indicate that bulk conditioning contributes transcriptional information beyond cellular composition.

We next investigated whether broad gene expression improved the compatibility with STATE-SE. Restricting to the core gene panel yielded cosine similarities of only 0.195 and 0.199 relative to full input embeddings. Broad gene inputs increased the similarities to 0.975 and 0.952 (**Fig. 2d**). Similarly, extending gene coverage increased the mean cosine similarity to measured lineage centroids from 0.167 to 0.712 in breast cancer and from 0.111 to 0.602 in ovarian cancer (**Fig. 2e**). Generated populations also occupied lineage-associated regions alongside measured cells from the TNBC and SPECTRUM reference cohorts in the STATE embedding space (**Fig. 2f**).

### Bulk2STATE enables perturbation prediction from bulk transcriptomes

After establishing the compatibility of Bulk2STATE generations with STATE representations, we investigated whether bulk inputs could retain the perturbation prediction performance of STATE. We used the 64,000-step pretrained STATE checkpoint for Tahoe-100M and evaluated a subset of 195 drug–dose conditions spanning 148 compounds across the same five test cell lines in STATE [4]. We compared pseudobulk profiles aggregated from measured control cells and independent bulk transcriptomes (**Fig. 3a**). Generated and measured control populations were then supplied to the STATE model. Bulk2STATE inputs generated from pseudobulk achieved a perturbation discrimination score (PDS-L1) of 0.865 and a Pearson correlation of differential expression vectors (Pearson Δ) of 0.388, compared with 0.726 and 0.322, respectively, for measured-cell inputs. Replicated bulk profiles yielded lower performance (**Fig. 3b**). We also used independent bulk transcriptomes from the Cancer Cell Line Encyclopedia (CCLE) [6] and Genentech [19], each covering four benchmark cell lines. Bulk inputs achieved PDS-L1 scores of 0.896 and 0.848, respectively, compared with 0.743 and 0.723 for the corresponding measured-cell references. Pearson Δ values reached 0.388 and 0.376 compared with 0.324 and 0.332 for measured inputs (**Fig. 3b**). Thus, bulk-derived predictions recapitulated major patterns of observed gene expression changes across perturbations (**Fig. 3c**).

**Fig. 3.**
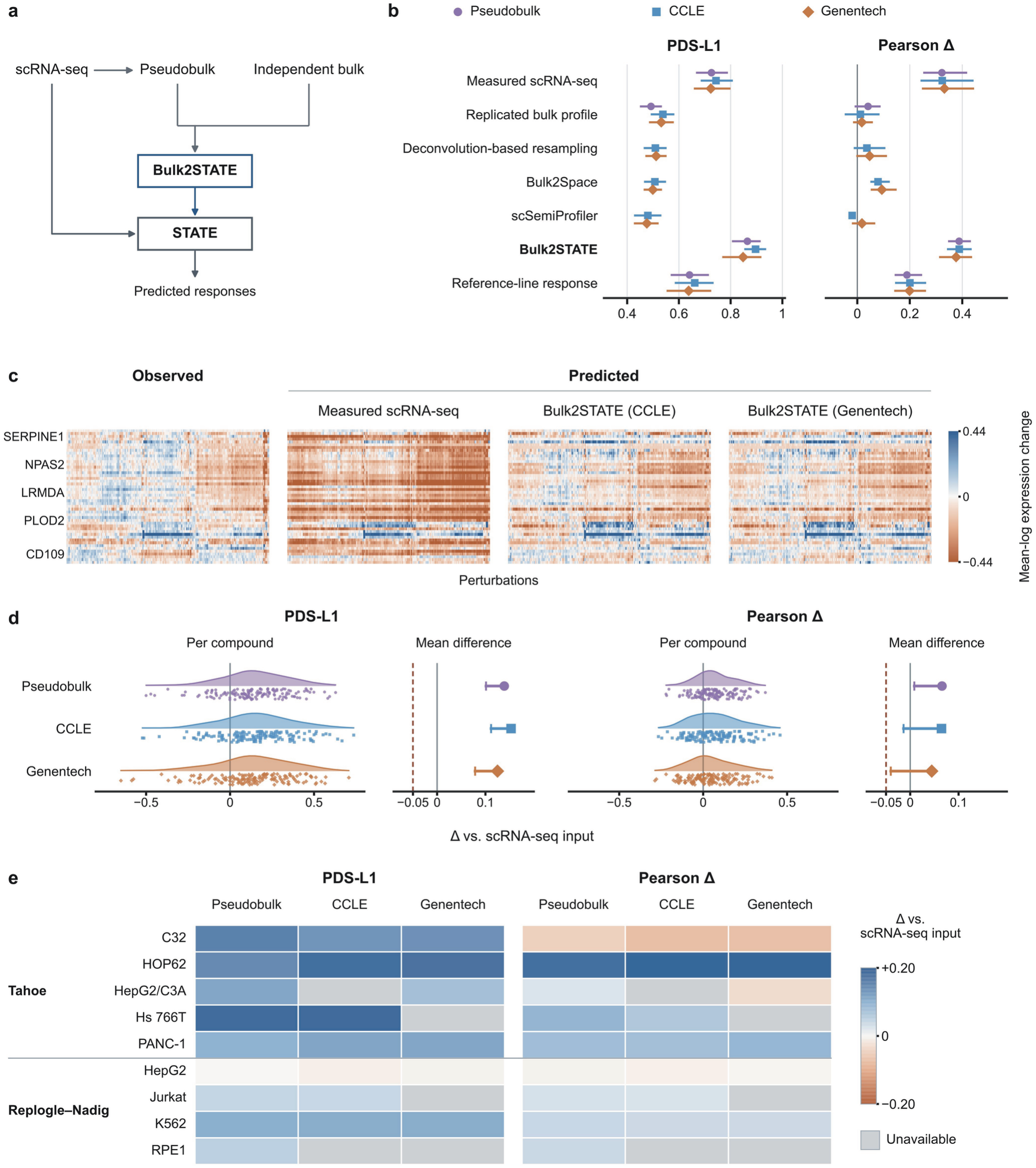
Preservation of STATE perturbation prediction using bulk inputs. **a**, Evaluation workflow using measured control cells, matched pseudobulk and independently measured bulk transcriptomes with frozen STATE. The Tahoe benchmark comprises five cell lines, 148 compounds and 195 drug–dose conditions. **b**, Comparison of input construction methods using the L1-based perturbation discrimination score (PDS-L1) and Pearson correlation of transcriptional response vectors (Pearson Δ). Pseudobulk covers five cell lines, whereas CCLE and Genentech each cover four. Points and bars indicate means and 95% bootstrap CIs. **c**, Observed and predicted mean-log expression changes for the 48 genes with the highest observed response variance across 195 drug–dose conditions, averaged over common cell lines. **d**, Compound-level distributions and mean paired differences relative to measured-cell inputs. Horizontal bars indicate one-sided 95% lower confidence bounds. The non-inferiority margin is −0.05 for both endpoints. **e**, Cell-line-specific differences in PDS-L1 and Pearson Δ relative to the corresponding measured-cell inputs in the Tahoe and Replogle–Nadig benchmarks. Grey indicates unavailable inputs. Alt text: In Tahoe, all six lower confidence bounds exceed the non-inferiority margin. For C32, all three bulk sources yield lower response correlations than measured single-cell inputs.

We assessed functional preservation through paired non-inferiority analyses of PDS-L1 and Pearson Δ, using a margin of −0.05 for both endpoints. All three bulk input sources met both overall non-inferiority criteria (**Fig. 3d**). At the individual cell-line level, PDS-L1 increased in all 13 evaluable source–cell-line combinations, whereas Pearson Δ increased in nine, with consistent reductions for C32 (**Fig. 3e**). We further evaluated genetic perturbation prediction using the Replogle–Nadig benchmark, comprising 64 shared CRISPRi targets across four cell lines. Matched pseudobulk inputs increased mean PDS-L1 from 0.545 to 0.593 and Pearson Δ from 0.050 to 0.076 (**Fig. 3e**). Bulk2STATE preserved the perturbation prediction performance of STATE across diverse bulk transcriptome sources.

### Bulk2STATE extends STATE to population response prediction

We examined whether STATE predictions could be translated into population-level transcriptional responses, which were defined by aggregating measured unique molecular identifier (UMI) counts before normalization and logarithmic transformation. Among seven readout methods, a calibrated mean-log response (R1) reduced pseudobulk response RMSE from 0.0889 to 0.0833.

We compared population-level predictions from measured and bulk-derived cellular inputs against UMI-aggregated perturbation responses in Tahoe. Across the respective evaluation sets, mean Pearson Δ values reached 0.369, 0.369 and 0.356 for matched pseudobulk, CCLE and Genentech, respectively, compared with 0.290, 0.320 and 0.274 for the corresponding measured-cell inputs (**Fig. 4a**). Bulk2STATE also supported downstream perturbation analyses, with predicted transcriptional response strengths correlating with observed compound rankings across 148 compounds (Spearman ρ = 0.635 and 0.602 for CCLE and Genentech, respectively; **Fig. 4b**). Among cell line perturbation combinations successfully predicted by STATE using measured cells, Bulk2STATE retained 89.5% (145/162), 82.1% (128/156) and 85.6% (83/97) of responses according to accuracy, perturbation discrimination and error-improvement criteria (**Fig. 4c**).

**Fig. 4.**
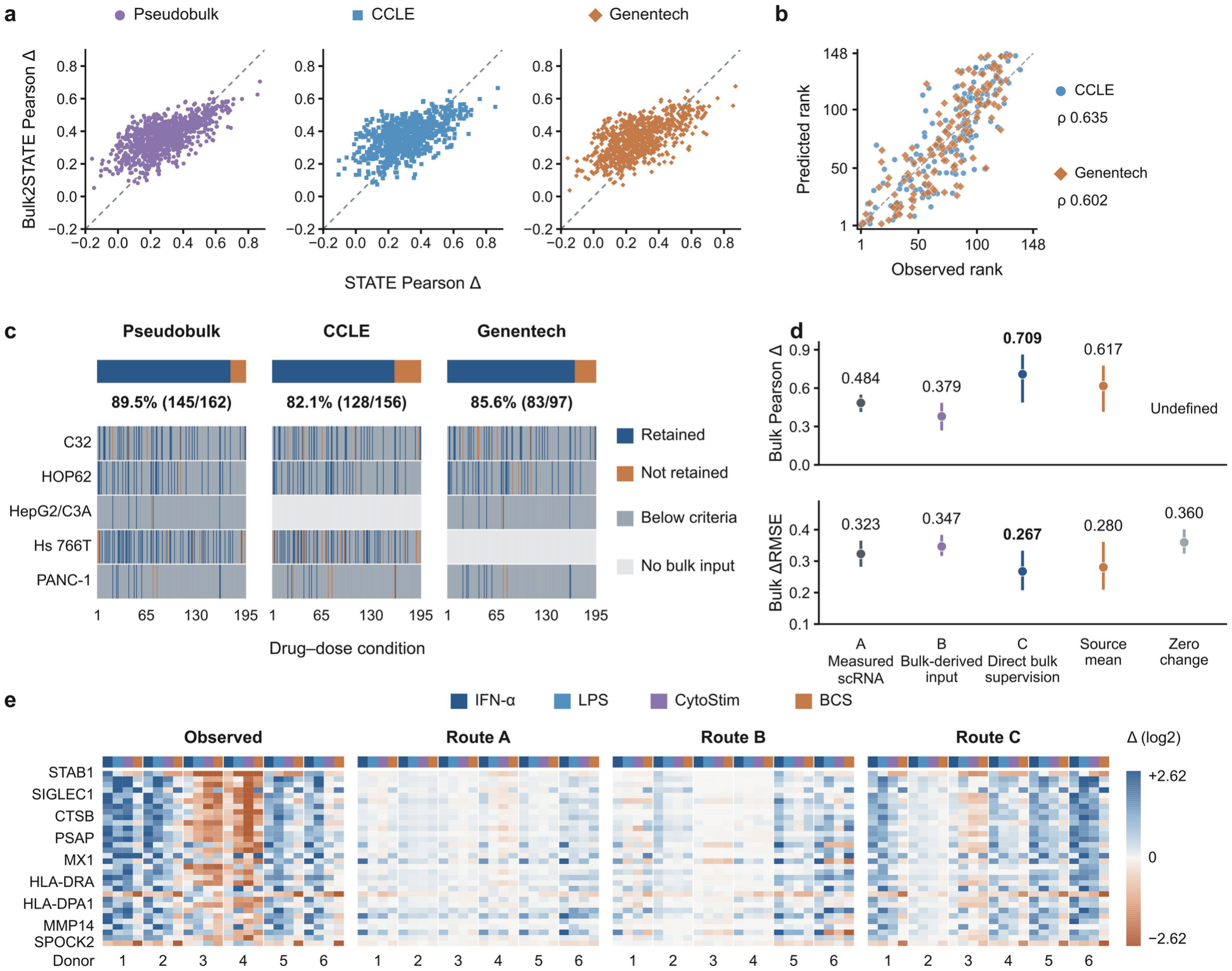
Extension of STATE to population response prediction and bulk supervision. **a**, Condition-level Pearson Δ values obtained using measured and bulk-derived single-cell inputs against UMI-aggregated population responses. Dashed lines indicate identity. **b**, Agreement between predicted and observed response-strength rankings across 148 compounds. *ρ* denotes mean Spearman correlation. **c**, Retention of responses meeting the measured-input criteria: Pearson Δ ≥ 0.30, empirical wrong-perturbation *P* ≤ 0.05 and lower MSE than zero-change and reference-background predictions. Retention requires all three generation seeds to meet these criteria. **d**, Prediction of experimentally measured bulk responses in the Wood PBMC dataset using measured single-cell supervision and inference (A), single-cell supervision with bulk-derived inference inputs (B), and direct bulk supervision with bulk-derived inputs (C). Evaluation uses leave-one-donor-out adaptation across six donors and four stimuli at 48 h. Source mean denotes the mean response to the same stimulus across source donors. Points indicate mean performance and bars indicate 95% confidence intervals. Pearson Δ is undefined for zero-change predictions. **e**, Observed and predicted bulk expression changes. Blue indicates increases and orange indicates decreases. UMI, unique molecular identifier; PBMC, peripheral blood mononuclear cell; RMSE, root mean squared error. Alt text: Coloured grids show that all three bulk inputs retain most qualifying responses. In immune cells, direct bulk supervision yields the highest mean correlation and lowest mean prediction error.

While the preceding experiments extended the input of STATE, adaptation to new experimental systems usually requires perturbation supervision from measured single-cell data. To further extend STATE to studies with only bulk transcriptomic measurements, we developed a bulk-supervised adaptation strategy that replaces single-cell perturbation supervision with measured bulk responses. Predicted cellular responses were aggregated at the population level, and STATE-ST was optimized against measured bulk perturbation responses from source backgrounds within each study. We evaluated this strategy using a dual-modality peripheral blood mononuclear cell (PBMC) stimulation dataset comprising six donors exposed to four immune stimuli [22]. Three routes were compared: measured single-cell supervision and inference (A), single-cell supervision with bulk-derived inputs (B), and direct bulk response supervision with bulk-derived inputs (C). Each donor was held out in turn, with adaptation and calibration restricted to the remaining donors. Across 24 held-out donor–stimulus combinations, route C achieved a mean Pearson Δ of 0.709 and a ΔRMSE of 0.267, compared with 0.484 and 0.323 for route A and 0.379 and 0.347 for route B. Route C reduced mean squared error by 40.6% relative to zero change, while the same-stimulus source-mean baseline achieved a correlation of 0.617 and a ΔRMSE of 0.280. Relative to the source mean, route C increased Pearson Δ by 0.092 (95% CI, 0.033–0.151), whereas the ΔRMSE difference was −0.013 (95% CI, −0.055–0.033), indicating uncertainty in the improvement in prediction error (**Fig. 4d**). The predicted transcriptional signatures of route C more closely resembled the observed bulk responses in both expression direction and magnitude than those of the alternative STATE-based routes (**Fig. 4e**). These results demonstrate that Bulk2STATE extends STATE to population-level response prediction and enables adaptation using bulk perturbation responses.

### Applicability of bulk-supervised perturbation modelling across biological systems

We evaluated the applicability across a collection of public human transcriptomic studies containing measured control and perturbed bulk RNA-seq profiles. We restricted the complete-case analysis to 79 studies with at least three independent biological backgrounds and defined Pearson correlations for all evaluated responses. Within each study, STATE-ST was adapted using measured bulk responses from source backgrounds and evaluated on held-out backgrounds using only their control bulk profiles and perturbation specifications. Among the 79 studies, 45 (57.0%) met the point-estimate criteria of mean Pearson Δ ≥ 0.30 and positive absolute and relative MSE gains over zero-change predictions. Of these, 38 studies (48.1% of the complete-case cohort) additionally met the joint statistical criteria, requiring positive one-sided 95% lower confidence bounds for all three metrics. Median study-level Pearson Δ values were 0.61 for studies meeting the joint criteria, 0.49 for the seven studies meeting only the point-estimate criteria, and 0.27 for the remaining 34 studies (**Fig. 5a**).

**Fig. 5.**
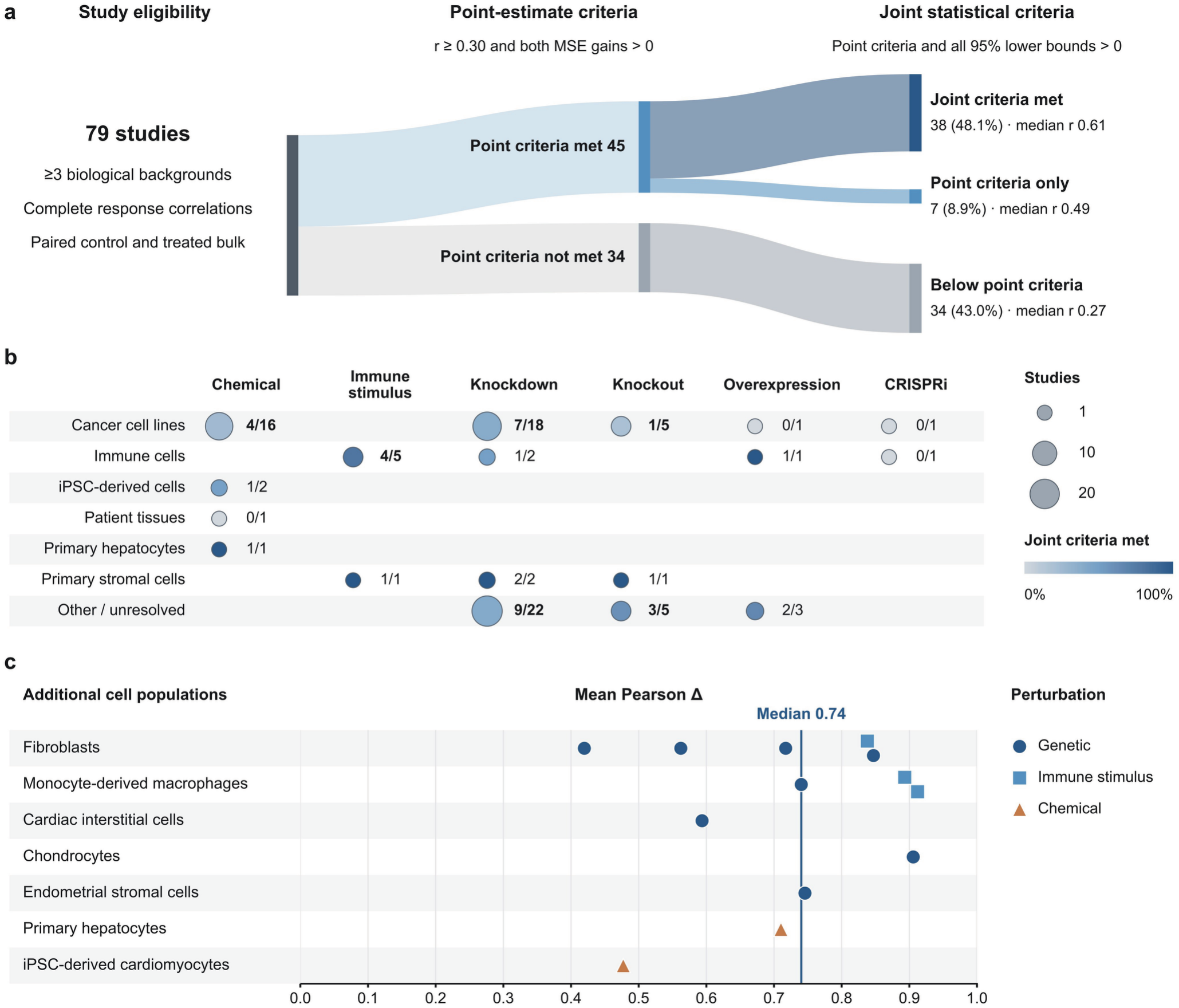
Applicability of bulk-supervised perturbation modelling across biological systems. **a**, Study-level prediction support across 79 public bulk perturbation studies with at least three independent biological backgrounds and complete response correlations. Point-estimate criteria require mean Pearson Δ ≥ 0.30 and positive absolute and relative MSE gains over zero change. Joint statistical criteria additionally require positive one-sided 95% lower confidence bounds for all three metrics. Alluvial widths indicate study counts. Predictions are evaluated on held-out biological backgrounds following within-study adaptation. **b**, Numbers of studies satisfying the joint criteria relative to the total numbers evaluated in the displayed biological systems and perturbation classes. Bubble area indicates study count and color indicates the proportion meeting the joint criteria. Studies may contribute to multiple categories. **c**, Additional cell populations. The seven populations shown were not in the three main single-cell perturbation benchmarks of STATE. Each point shows the mean Pearson Δ between predicted and observed expression changes in one study. Colors and symbols indicate perturbation class. The solid line marks the median of the 13 population-specific estimates. MSE, mean squared error; CRISPRi, CRISPR interference; iPSC, induced pluripotent stem cell. Alt text: Thirteen of the thirty-eight qualifying studies cover seven additional cell populations. Each dot shows the mean response correlation for one population in one study. The median is 0.74.

The supported studies spanned diverse biological systems and intervention classes, including cancer cell lines, immune cells, induced pluripotent stem cell (iPSC)-derived cells, primary hepatocytes and primary stromal cells. Favorable results were observed in immune stimulation and primary-cell studies. Four of five immune-cell stimulation studies, one primary hepatocyte drug perturbation study and two primary stromal cell knockdown studies satisfied the joint prediction criteria.

Among cancer cell lines, 4 of 16 chemical perturbation studies and 7 of 18 knockdown studies met the joint criteria (**Fig. 5b**). Seven cell populations were not represented in the single-cell perturbation benchmarks of STATE [4] (**Fig. 5c**), including fibroblasts, monocyte-derived macrophages, cardiac interstitial cells, chondrocytes, endometrial stromal cells, primary hepatocytes and iPSC-derived cardiomyocytes. Across these populations, mean Pearson Δ ranged from 0.42 to 0.91, with a median of 0.74.

## Discussion

Bulk2STATE uses bulk transcriptomes to address two data requirements for perturbation prediction. AIVC models such as STATE rely on baseline single-cell profiles to represent cellular contexts and on experimentally measured perturbation responses to learn how cells respond to specific stimuli [4]. Perturb-seq provides such stimulus–response information, although limitations in transcript capture efficiency and sequencing depth constrain the scale of perturbation screens [2,23,24]. In addition, despite the rapid growth of public scRNA-seq resources, their coverage of cell types and tissues remains more limited than that of conventional bulk RNA-seq. Among the 3,405 human cell lines with bulk RNA-seq data in PreBULK or CCLE, we identified public scRNA-seq studies for 650 (19.1%) and candidate baseline profiles for only 309 (9.1%) (**Supplementary Table 2**). Even for perturbations already encountered during training, applying STATE to new cellular contexts remains limited by the availability of suitable baseline single-cell profiles. Bulk2STATE generates baseline single-cell profiles from bulk transcriptomes and uses measured bulk responses to adapt STATE-ST to new experimental systems.

Existing bulk-to-single-cell approaches have focused on recovering cellular composition, expression heterogeneity or cellular profiles [8,14-16]. For perturbation prediction, differences between samples must remain detectable after downstream embedding. STATE-SE encodes the transcriptional states of individual cell types or tissues, and STATE-ST uses sets of these cellular representations to predict responses to a specified perturbation [4]. Bulk2STATE models cellular states using a core set of genes and employs two decoders to extend gene coverage for downstream STATE-SE encoding. The extended decoder uses the target bulk transcriptome to constrain the population-level expression of the additional genes. Our results show that broader gene coverage improves alignment of cellular representations and that bulk conditioning retains a measurable component of patient-associated transcriptional information beyond cellular composition.

The Tahoe benchmark directly evaluated whether generated profiles could substitute for measured control cells without retraining STATE. Cells generated from CCLE and Genentech bulk transcriptomes maintained the overall perturbation prediction performance of STATE. These findings indicate that baseline expression profiles collected independently of a perturbation experiment can be reused to predict transcriptional responses to drugs represented during training. This capability may facilitate the prioritization of compounds for experimental testing in cellular backgrounds with limited single-cell data. Beyond their use as baseline inputs, bulk transcriptomes can also provide perturbation supervision. By linking predicted cellular responses to population-level expression changes through a calibrated readout, Bulk2STATE enables STATE-ST to learn from experimentally measured bulk responses. These findings suggest that existing bulk perturbation datasets can extend virtual cell modelling to biological systems with limited single-cell perturbation data.

Distinct cellular backgrounds may exhibit shared transcriptional responses to a given perturbation [25,26]. In the PBMC study, the mean response of training donors to the same stimulus correlated strongly with the observed response in the held-out donor. Bulk2STATE improved this correlation, although the reduction in prediction error relative to the donor mean was less certain. Whether the variation in baseline expression retained by Bulk2STATE helps predict individual responses remains unclear. A direct test would assess whether baseline expression predicts the direction and magnitude of each donor’s deviation from the mean response of the training donors. Modeling these deviations in drug perturbation studies could also help identify cellular features associated with differences in drug sensitivity.

Nevertheless, several challenges remain. First, the generation of Bulk2STATE is limited by the diversity of training data. Although it was pretrained on approximately 33 million Tahoe-100M cells, these are mainly cancer cell lines, while paired bulk and single-cell transcriptomes are limited to breast tumors. Consequently, the generated populations may preferentially reflect cellular states represented in the training data, particularly when modelling rare populations or unrepresented biological contexts. Extending training sets across tissues, disease stages and cellular states, as well as more refined modelling of heterogeneity, could improve the representation. Second, while Bulk2STATE captured aspects of perturbation programs across biological backgrounds, predicting the magnitude and direction of context-specific response deviations remains more challenging. This distinction is important for identifying differential drug sensitivity and patient-specific responses. Incorporating more diverse perturbation supervision and explicitly modelling response variation across cellular backgrounds may strengthen the connection between reconstructed cellular states and their predicted responses. Third, generalization to unseen perturbations is restricted because STATE-ST learns a representation for each perturbation label [4] and cannot infer a perturbation-specific response from a new label alone. Extending Bulk2STATE to unseen perturbations may require encoding functional relationships among genes. Future investigations addressing these challenges could further advance Bulk2STATE from a bridging framework towards a more context-aware and biologically informative platform for virtual cell perturbation modelling.

## Materials and methods

### The architecture of the Bulk2STATE model

Given a bulk profile *b*, Bulk2STATE generates counts for *N* cells across 1,930 core (*C*) and 18,138 extended (*ℰ*) genes (Fig. 1a).

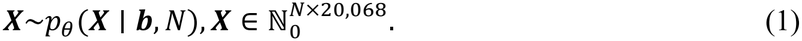

We divided bulk abundance *b*_*g*_ by the core-gene total *B*_*C*_ = ∑_*h*∈*C*_ *b*_*h*_ to obtain fractions *p*_*g*_ . We normalized pooled single-cell counts identically to obtain pseudobulk fractions ***s***. Both profiles underwent the same transformation

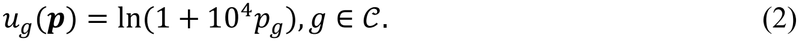

The bulk adapter mapped ***u***(***p***) to a 128-dimensional vector ***h***_*b*_ . Gene-specific offsets ***a*** captured systematic assay differences. The adapted fractions were

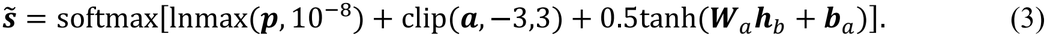

We initialized the offsets from mean log pseudobulk-to-bulk ratios across training patients. The composition network encoded 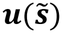 into a specimen state and nine cell-type logits, both adjusted by adapter residuals. Separate softmax functions yielded type probabilities π_*k*_ and conditional probabilities ω_*j*∣*k*_ for two components per type. For standardized latent state ***v***, the joint weights and conditional density were

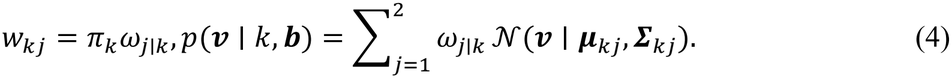

The specimen state determined each component’s mean and covariance 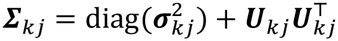, where the second term had rank at most four. We initialized component means by k-means clustering of training cells’ posterior means within each type.

At inference, we used systematic resampling of the 18 component weights to assign cells to nine breast tumor cell types [20]. We randomly permuted the assignments and retained only the cell-type labels.

The negative binomial variational autoencoder (NB-VAE) encoded log1p-transformed counts normalized to 10,000 per cell. For cell *i*, the 64-dimensional Gaussian posterior had mean *m*_*i*_ and log variance *l*_*i*_.

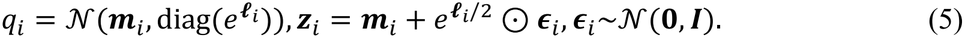

We scaled decoder probabilities by observed panel depth to obtain mean *µ*_*ig*_ . With gene-specific inverse dispersion *θ*_*g*_, the negative binomial (NB) variance was 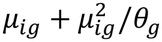 . For counts *Y*_*ig*_ on panel *P*, we averaged the following loss over cells

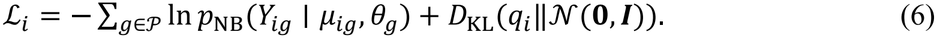

During tumor fine-tuning, we zero-filled 70 unavailable inputs from the 2,000 Tahoe genes, masked their decoder logits and divided the loss by 1,930.

We estimated coordinate means and standard deviations (SDs) from the first two posterior moments, weighting training patients equally. The mixture and extended decoder used ***v***_*i*_ = (***z***_*i*_ − ***μ***_***z***_)/**σ**_***z***_.

We standardized adapter features and clipped them to [−5, 5] to obtain *c*_0_. We added a learned gene embedding to each encoded value of *u*_*g*_(*p*) before four Transformer layers [17]. Attention pooling over normalized tokens *H*_*g*_ yielded a bounded correction to *c*_0_.

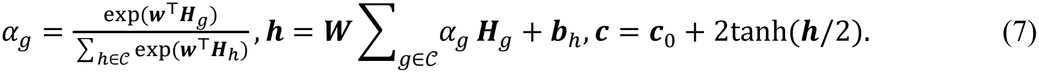

The Bayesian flow network (BFN) [18] modeled *x*_*i*_ = (*v*_*i*_ − *µ*_*k*_)/*σ*_*k*_ using type-specific training means and population SDs (minimum 0.1). For each posterior draw ***x***, we sampled time *t* uniformly on [0, 1] and drew independent standard Gaussian noise ***ϵ***. With final noise scale *σ*_1_ = 0.02, the noisy mean was

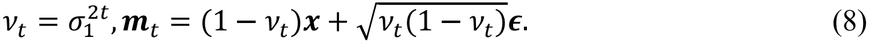

The residual network *f*_*θ*_ took the noisy mean, bulk condition, cell-type embedding, time *t* and its Fourier features as inputs. For *d* = 64, the clean-state estimate and loss were

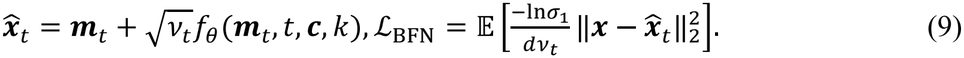

We averaged over cells, posterior draws, times and noise. We initialized the mean ***m*** at zero and precision *ρ* at one. At step *j* = 1, …, *K* (*K* = 128), we evaluated the BFN at *t* = (*j* − 1)/*K* and drew a Gaussian message ***η***_*j*_ with mean 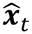 and covariance ***I***/*a*_*j*_.

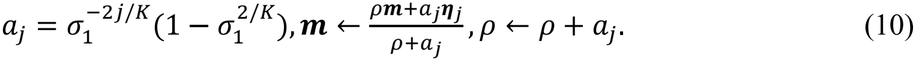

At *t* = 1, we reversed type-specific then patient-weighted standardization of 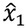 to recover *v*_*i*_ and *z*_*i*_.

The core decoder added a learned cell-type embedding to ***z***_*i*_ and scaled gene probabilities by a library size drawn from a type-specific log-normal distribution. Sampled NB counts summed to the realized core depth 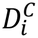 .

For extended genes, we concatenated ***v***_*i*_ and a 16-dimensional type embedding into ***a***_*i*_. A conditional prior and an approximate posterior described a 32-dimensional stochastic expression program 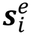 . The posterior also used observed extended counts 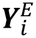 after log-normalization to 10,000 per cell.

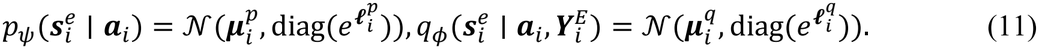

The decoder combined *a*_*i*_ with a posterior draw during training or a prior draw at inference and added type-specific gene biases before softmax.

During training, we floored the observed extended depth 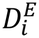 at one. A separate network predicted the mean *d*_*i*_ and log variance *l*_*i*_ of 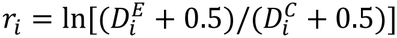 . The loss combined the NB negative log-likelihood *L*_NB_ at observed depth, a Kullback–Leibler penalty and a Gaussian depth loss.

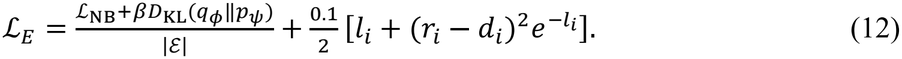

We averaged this loss over cells and increased *β* from 0.1 in epoch one to 1 in epoch ten. At inference, we clipped a sampled log ratio to [−2, 4] and multiplied its exponential by max 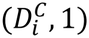 .

For training patient *j*, we divided pooled counts of extended gene *g* by pooled core counts to obtain 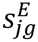 . The bulk counterpart was 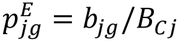 . All panel genes were measured in all *J* training patients in a fold. The extended-gene calibration offset was

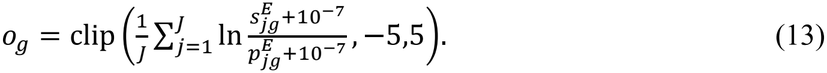

We used the mean realized core depth 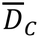, including zeros, and mean unadjusted prediction 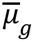 to calculate a target for each measured gene.

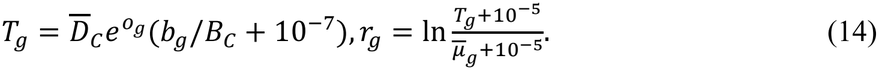

We set *r*_*g*_ = 0 for missing genes and retained measured zeros in equation (14). Calibration strength *λ* controlled the adjustment before NB sampling.

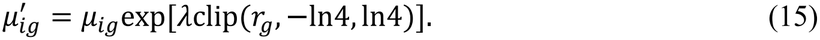

Core-only generation stopped after core decoding. Full-to-broad generation calibrated extended counts, whereas core-to-broad generation omitted calibration.

We trained the generator with AdamW [27]. We pretrained the NB-VAE on Tahoe controls, then on controls and treated cells [3]. Within breast tumor folds [20], we first fine-tuned without labels, then jointly updated the NB-VAE and a zero-initialized decoder type embedding.

With the NB-VAE fixed, we pooled 128–1,024 cells per patient. We chose between two equally likely strategies, either resampling cells directly or sampling within types according to proportions drawn from a Dirichlet distribution. After mixture training, we froze the composition encoder and trained the adapter, reverse mapping and mixture heads on paired assays.

We defined *D* as the mean negative log density conditional on cell type in equation (4), divided by 64, and *H* as the cross-entropy between observed and predicted type frequencies. We decoded eight draws per component and weighted mean gene probabilities by *w*_*kj*_ and expected type-specific depth. After normalization and transformation by equation (2), we computed mean squared errors (MSEs) for decoded and adapted profiles against pseudobulk (*E*_*s*_ and *E*_*a*_) and the reverse-mapped profile against bulk (*E*_*b*_ ). The pseudobulk objective was *D* + *H* + 2*E*_*s*_. For paired data, we minimized

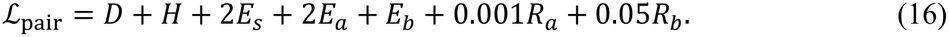

The penalties *R*_*a*_ and *R*_*b*_ regularized the adapter and reverse mapping, respectively. We selected mixture and adapter checkpoints by mean patient-level sliced Wasserstein distance on validation data.

With the adapter and composition model fixed, we trained the BFN and extended decoder separately. We selected the BFN by validation errors in patient-centered and cell-type aggregate profiles, the extended decoder by patient-averaged validation loss and the Transformer by validation loss in equation (9). We selected *λ* using validation errors in aggregate expression, projected distributions and within-type covariance. Each fold supplied approximately one-third of cells per external sample. File S1 (sections S1–S4) describes the architecture, training schedule and selection criteria.

After normalization to 4,000 counts per cell and log1p transformation, STATE-SE (600 million parameters) [4] encoded measured and generated controls using expression and gene symbols. A linear projection of the final dataset token added ten coordinates to each 2,048-dimensional embedding.

With STATE-SE and STATE-ST fixed, we ran STATE-ST twice on identically ordered controls, changing only the perturbation label (Fig. 1b). Observed contrasts used separate treated and control populations. Both responses compared mean log expression under perturbation *p* and control 0.

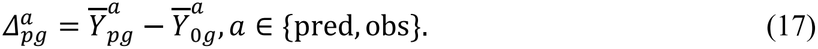

We used pooled unique molecular identifier (UMI) counts per Tahoe arm and measured bulk counts for Wood. We normalized ***n*** across all genes before panel selection (1,889 genes in Tahoe).

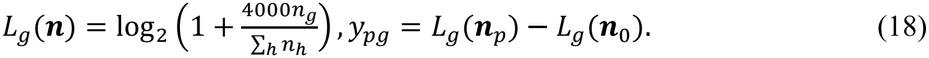

Mean log expression generally differs from the logarithm of pooled abundance. The calibrated mean-log readout (R1) gave

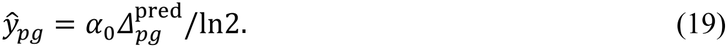

We fitted a non-negative slope through the origin using 195 conditions per source line (A549, AN3 CA and NCI-H23), weighting lines, compounds within lines and doses within compounds equally. We fixed *α*_0_ = 0.538126 across inputs. We compared seven readouts using root mean squared error (RMSE). R1 had the lowest average RMSE with matched pseudobulk (File S1, section S5). The same five test lines informed readout selection and evaluation, making the Tahoe population-level comparisons exploratory.

With Bulk2STATE and STATE-SE frozen, we trained STATE-ST on measured bulk responses using identical bulk-derived controls in both branches. For cell set *s* and gene *g*, we defined 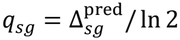 and minimized MSE across *S* cell sets and *G* genes at fixed *α*_0_.

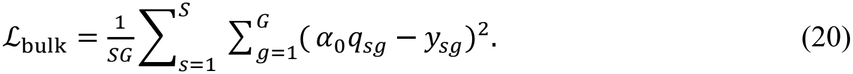

Where available, we used independent source validation backgrounds to fit a non-negative slope across responses *p* and shared genes.

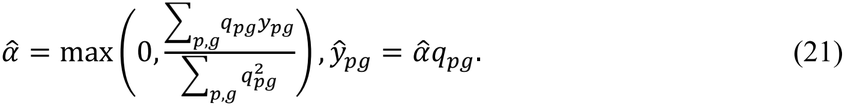

We retained the slope when refitting STATE-ST on all source backgrounds. In the absence of independent source validation, we used *α*_0_.

### Datasets and preprocessing

Expanded Tahoe-100M pretraining [3] used 33,003,402 cells from 1,200 control and 20,308 treated groups on plates 1–12. We reserved 477 groups on plate 13 for validation. Each of three folds split 24 patients with paired breast tumor profiles (GSE176078) [20] into 12 training, four validation and eight test patients. We evaluated cross-tissue transfer in seven ovarian cancer patients (GSE217517) [21]. Independent pretreatment atlases of triple-negative breast cancer [28] and high-grade serous ovarian cancer (SPECTRUM) [29] provided 6,167 evaluation cells from 21 and nine donors, respectively. We projected cells generated from three TCGA-BRCA [30] and three TCGA-OV [31] tumors into these atlases.

The Tahoe benchmark comprised 195 drug–dose conditions for 148 compounds in C32, HOP62, HepG2/C3A, Hs 766T and PANC-1 [3,4]. These included 100 original conditions, 48 additional compounds and 47 additional doses. Independent bulk profiles from CCLE [6] and Genentech [19] each covered four lines. Tahoe STATE-ST training excluded all five. We matched recorded drug names and doses (μM) within lines and across all 50 pretraining lines. We tested CRISPR interference (CRISPRi) in K562 and RPE1 [2] and HepG2 and Jurkat (GSE264667) [32].

We matched bulk expected counts (GSE327707) and single-cell UMI counts (GSE327907) for peripheral blood mononuclear cells (PBMCs) from six Wood donors [22] across an unstimulated state and four 48-h treatments, yielding 24 responses. The treatments were interferon-α, lipopolysaccharide, CytoStim and B cell stimulator cells.

We mapped genes by Ensembl identifier, symbol and annotated aliases, excluding ambiguous matches. We used linear abundances throughout, including supplied breast tumor values, unstranded ovarian and TCGA counts, DepMap read estimates for CCLE and raw Genentech counts. We zero-filled missing genes and recorded their absence separately. For new inputs, full-to-broad generation required a positive core total and coverage of at least 99% of core and 90% of extended genes.

### Benchmarking cellular reconstruction

We compared Bulk2STATE, reference-cell resampling, Bulk2Space [8] and scSemiProfiler [14] using five draws of 2,000 cells per preparation and method (Fig. 2a,b). Resampling and Bulk2Space estimated type proportions by non-negative least squares on marker genes. For scSemiProfiler, we selected the nearest eligible training patient in log-normalized bulk expression. A shared breast reference supplied the projection and lineage classifier. We visualized cells by uniform manifold approximation and projection (UMAP) [33].

We measured mean absolute error in lineage proportions and assessed coverage, including rare lineages (<5%). We considered lineages with at least 20 measured cells and counted them as recovered if at least 20 cells were generated. The remaining metrics required at least 20 cells per lineage in every population and draw. We correlated lineage profiles across 1,930 breast or 1,928 ovarian genes before and after centering across patients by method, lineage and stratum (breast fold or ovarian preparation). We compared gene-wise SDs and assessed multivariate variation using energy distance and relative covariance error (File S1, section S7). We averaged scores across draws within patients. Before calibration, we exchanged bulk profiles between patients within strata, holding type allocations fixed (Fig. 2c). For core and broad panels, we measured cosine similarity to each atlas cell’s full-input embedding (Fig. 2d) and between generated and measured lineage centroids (Fig. 2e).

### Benchmarking perturbation prediction

We compared measured controls with cells generated from matched pseudobulk or independent bulk using identical checkpoints within each line (Fig. 3). Tahoe used STATE-ST at 64,000 steps, 256 input cells and 256 independent scoring cells per arm. For the Tahoe benchmark, we compared Bulk2STATE with replicated bulk profiles, deconvolution-based resampling, Bulk2Space and scSemiProfiler. We also used measured perturbation responses from NCI-H23 as a reference-line baseline (Fig. 3b). For CRISPRi, each 120,000-step Replogle–Nadig checkpoint excluded perturbed responses from its test line. We used 64 cells per arm and 64 targets shared across four lines. Matched pseudobulk used the measured input cells, which we excluded from scoring. We compared methods on lines available for each source.

We evaluated cellular responses across all 2,000 STATE-ST outputs. Pearson Δ was the correlation between predicted and observed response vectors. For perturbation discrimination [4], we ranked *K* measured responses from the same line by increasing L1 distance to each prediction. We used NumPy’s default argsort order. The correct response’s zero-based position gave

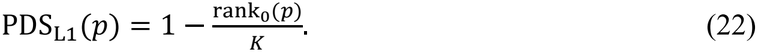

For each CRISPRi query we removed the targeted gene, if present, from all distance calculations and retained it for Pearson Δ. We averaged scores over seeds, doses within compounds, compounds within lines and lines within each source.

For population responses (Fig. 4a–c), we averaged root mean square response amplitudes over doses and compared compound rankings by Spearman correlation. Measured inputs qualified if Pearson Δ was at least 0.30, the empirical mismatch score was at most 0.05 and MSE was lower than for both zero change and the mean same-drug response from pooled counts in three source lines. Retention required all three generation seeds to qualify. For each query, all inputs shared 39 alternative compounds. Of *n* finite mismatch correlations, *k* matched or exceeded the correct-label correlation. The score was 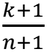 for *n* ≥ 19 (File S1, section S8).

### Evaluation of bulk-supervised adaptation

In leave-one-donor-out evaluation of Wood PBMCs, we trained on three donors, selected training duration and calibrated on two, then refitted on all five. We initialized both models from the Parse zero-shot checkpoint, removed donor batch encoding and reinitialized the perturbation encoder and gene decoder. Routes A and B shared a model trained on measured cells with equally weighted energy-distance losses in embedding and gene expression spaces. At inference, A used measured controls and B used generated controls. Route C used generated controls and bulk supervision via equation (20). For B and C, we averaged signed predictions across three draws of 256 cells. We evaluated 1,992 shared genes against zero change and the same-stimulus mean of the five source donors (Fig. 4d,e and File S1, section S9).

Across *G* genes, we computed model MSE *M*, zero-change MSE *M*_0_ and absolute and relative error reductions *A* and *R*.

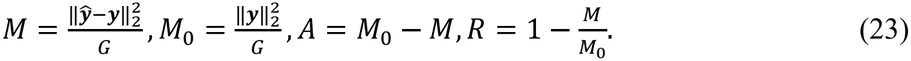

RMSE was 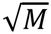 . Relative reduction was undefined for *M*_0_ = 0 . For Wood, we calculated the percentage MSE reduction as 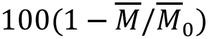, averaging each MSE across 24 responses.

We included 79 human bulk RNA-seq studies with at least three independent biological backgrounds and a defined Pearson Δ for every response. Within each study, we adapted STATE-ST on source bulk responses and predicted held-out responses from control bulk profiles and perturbation specifications alone. For Pearson Δ and both MSE gains (Eq. 23), we averaged exposures within perturbations, perturbations within backgrounds and backgrounds within studies, weighting each level equally. We summarized the proportion meeting the joint criteria by biological system and perturbation class (Fig. 5a,b).

In qualifying studies, we compared separately profiled populations identified from sample annotations with the Tahoe-100M, Replogle–Nadig and Parse-PBMC benchmarks [4]. We excluded cell lines and whole PBMCs, grouped related subtypes and distinguished monocyte-derived macrophages from monocytes. For additional populations, we reported the median of study–population mean Pearson Δ values (Fig. 5c).

### Statistical analysis

We resampled biological units jointly across methods, keeping generated cells, technical replicates and seeds. We used the 2.5th and 97.5th bootstrap percentiles for two-sided 95% intervals and the 5th or 95th percentile for one-sided 95% bounds. For Fig. 2c–e, we drew 10,000 paired samples of patients or atlas donors, stratifying breast patients by fold.

For Tahoe, we independently resampled lines and compounds 10,000 times. Non-inferiority required lower bounds above −0.05 for both generated-minus-measured score differences (Fig. 3d). For Wood, we averaged stimuli within donors and resampled the six donors 20,000 times.

For public bulk perturbation studies, the point-estimate criteria required a mean Pearson Δ of at least 0.30 and positive absolute and relative MSE gains over zero-change predictions. To meet the joint statistical criteria, studies additionally required positive one-sided 95% lower confidence bounds for all three metrics.

## Code availability

The code used for this study is available at https://github.com/Liangqt-lab/Bulk2STATE.git.

## Data availability

The breast and ovarian tumour datasets are available from GSE176078 [20], GSE217517 [21], BioProject PRJNA1041570 [28] and GEO GSE180661 [29]. Tumour expression profiles from TCGA-BRCA and TCGA-OV are available from the Genomic Data Commons [30,31]. Tahoe-100M is available on Hugging Face (tahoebio/Tahoe-100M) [3]. Bulk expression profiles for cancer cell lines are available from DepMap [6] and ArrayExpress (E-MTAB-2706) [19]. The genetic perturbation data are available from Replogle et al. [2] for K562 and RPE1 and from GSE264667 [32] for HepG2 and Jurkat. The Wood bulk and single-cell datasets are available from GSE327707 and GSE327907 [22]. The reference data used for gene selection are available from Parse Biosciences (10 Million Human PBMCs in a Single Experiment).

## CRediT author statement

Qiantong Liang: Conceptualization, Methodology, Software, Writing – original draft. Xinning Guo: Writing – review & editing. Qing Rex Lyu: Supervision, Conceptualization, Writing – review & editing.

## Acknowledgments

The authors acknowledge the use of ChatGPT (OpenAI, GPT-6.1) to assist with language refinement and code refactoring. All AI-assisted tasks were defined and supervised by the authors. All outputs were critically reviewed and edited by the authors, who take full responsibility for the final content.

