## Supplementary Tables for "Bulk2STATE extends single-cell perturbation modelling to bulk transcriptomes"

### Supplementary Table 1 | Human cell lines in PreBULK and CCLE

| Cell line category | PreBULK | CCLE | Shared | Combined |
| --- | ---: | ---: | ---: | ---: |
| Cancer cell line | 1,685 | 1,406 | 769 | 2,322 |
| Transformed cell line | 668 | 23 | 7 | 684 |
| Induced pluripotent stem cell | 108 | 0 | 0 | 108 |
| Embryonic stem cell | 90 | 0 | 0 | 90 |
| Finite cell line | 67 | 1 | 0 | 68 |
| Telomerase-immortalized cell line | 54 | 8 | 1 | 61 |
| Spontaneously immortalized cell line | 14 | 0 | 0 | 14 |
| Somatic stem cell | 9 | 0 | 0 | 9 |
| Hybrid cell line | 9 | 0 | 0 | 9 |
| Conditionally immortalized cell line | 5 | 0 | 0 | 5 |
| Hybridoma | 0 | 0 | 0 | 0 |
| Undefined cell line type | 0 | 35 | 0 | 35 |
| **Total unique cell lines** | **2,709** | **1,473** | **777** | **3,405** |

*Note.* Cell lines were mapped to Cellosaurus (release 57.0) and counted by unique accession, excluding unsupported matches. Shared and combined counts represent the intersection and union of PreBULK and CCLE, respectively. CCLE, Cancer Cell Line Encyclopedia.

### Supplementary Table 2 | scRNA-seq coverage by cell line category

| Cell line category | Total | scRNA-seq evidence | File or barcode checked | Candidate baselines | Explicitly untreated |
| --- | ---: | ---: | ---: | ---: | ---: |
| Cancer cell line | 2,322 | 579 (24.9) | 482 (20.8) | 284 (12.2) | 50 (2.2) |
| Transformed cell line | 684 | 20 (2.9) | 16 (2.3) | 6 (0.9) | 2 (0.3) |
| Induced pluripotent stem cell | 108 | 10 (9.3) | 5 (4.6) | 4 (3.7) | 0 (0.0) |
| Embryonic stem cell | 90 | 14 (15.6) | 8 (8.9) | 8 (8.9) | 0 (0.0) |
| Finite cell line | 68 | 10 (14.7) | 5 (7.4) | 2 (2.9) | 0 (0.0) |
| Telomerase-immortalized cell line | 61 | 7 (11.5) | 5 (8.2) | 1 (1.6) | 0 (0.0) |
| Spontaneously immortalized cell line | 14 | 4 (28.6) | 2 (14.3) | 2 (14.3) | 0 (0.0) |
| Somatic stem cell | 9 | 3 (33.3) | 1 (11.1) | 1 (11.1) | 0 (0.0) |
| Hybrid cell line | 9 | 1 (11.1) | 1 (11.1) | 0 (0.0) | 0 (0.0) |
| Conditionally immortalized cell line | 5 | 2 (40.0) | 2 (40.0) | 1 (20.0) | 1 (20.0) |
| Hybridoma | 0 | 0 | 0 | 0 | 0 |
| Undefined cell line type | 35 | 0 (0.0) | 0 (0.0) | 0 (0.0) | 0 (0.0) |
| **Total unique cell lines** | **3,405** | **650 (19.1)** | **527 (15.5)** | **309 (9.1)** | **53 (1.6)** |

*Note.* Values are presented as $n$ (% of the row total). Each successive column represents a subset of the preceding column. Candidate baselines include expression profiles from untreated, routinely cultured or pre-treatment cells.
